# N-Acetyl-Cysteine supplementation improves intestinal health but fails to ameliorate skeletal muscle wasting in a murine model of PDAC

**DOI:** 10.64898/2026.12.23.775276

**Authors:** Zachary R. Sechrist, Emily T. Tuttle, Gloria Asantewaa, Isaac S. Harris, Calvin L. Cole

## Abstract

Skeletal muscle wasting (SMW) is a debilitating co-morbidity associated with pancreatic ductal adenocarcinoma (PDAC). Currently, the etiology of SMW is unknown but is characterized as a metabolic syndrome that is frequently compounded by intestinal damage and malabsorption in patients with PDAC. Here, we show that a validated non-metastatic murine KCKO model of PDAC-associated SMW experiences significant perturbations to intestinal health, with reductions in colon length and increases in fecal moisture content. We find that levels of glutathione (GSH), an antioxidant shown to support whole-body metabolism, were significantly decreased in the intestines of tumor-bearing animals compared to controls. Transcriptional profiling of intestinal tissue revealed a reduction in genes associated with GSH production. Supplementation of PDAC animals with N-Acetyl-Cysteine (NAC), which has been shown to enhance GSH synthesis, resulted in improved intestinal health, including improved morphology, and rescue of colon length and fecal moisture content. Despite improved intestinal health, mice receiving NAC did not exhibit attenuation of SMW outcomes or improved overall survival. These data indicate that while PDAC tumors promote intestinal distress, it is not associated with the development of PDAC-associated SMW. Nonetheless, the addition of antioxidant therapy to standard of care treatment may alleviate intestinal dysfunction and potentially improve quality of life.

## Background

Cancer-associated skeletal muscle wasting (SMW) is a complicated, multiorgan disorder characterized by the progressive loss of skeletal muscle mass present in an estimated 50% of patients with a pan-cancer diagnosis(1–3). Patients with pancreatic ductal adenocarcinoma (PDAC) experience one of the highest rates of SMW at approximately 85%, with SMW being the primary cause of mortality in 33% of patients(4, 5). As such, SMW is intimately connected with reduced survival and worsened quality of life in this patient population(6). While methods of non-pharmacological intervention like exercise and nutritional support have been proposed to prevent the onset and/or progression of SMW, there are currently no effective or approved therapeutics to treat this disorder (7). Thus, an understanding of the underlying mechanisms of SMW is needed to develop therapies that can improve patient outcomes.

Dysregulation of cellular metabolism is a hallmark of cancer progression(8), which results in the production of reactive oxygen species (ROS) and an increased reliance on the endogenous production of antioxidants, such as glutathione (GSH) (9–11), to mitigate the increased ROS exposure and maintain cellular homeostasis(12, 13). Importantly, metabolic signaling from tumor cells has been shown to directly increase oxidative stress in murine myocytes in vitro (14), and is associated with SMW in rodent models of cancer(15). Both human patients and rat models of cancer-associated SMW exhibit morphological changes in the intestinal tract(16) accompanied by increased ROS damage, which is restored by GSH treatment(17) establishing a relationship between cancer-associated SMW, intestinal health, and antioxidant availability.

Previously, our group found that reducing whole-body GSH synthesis using an inducible knockout mouse model targeting glutamate-cysteine ligase catalytic subunit (GCLC), the rate-limiting step in GSH synthesis, led to a significant reduction in body weight, mimicking a cancer-associated SMW phenotype(18). Thus, we hypothesized that decreased GSH abundance could be contributing to SMW in our orthotopic murine model of PDAC. Herein we examine the impact of PDAC on intestinal GSH levels and health, and the progression of PDAC-associated SMW in an established non-metastatic Ptf1a^tm1-cre/+^;Kras^tm4Tyj^;Muc1^-/-^ (KCKO) model(19, 20). Further, we investigate the efficacy of N-Acetyl-Cysteine (NAC) supplementation, which has been previously shown to restore GSH levels in disease conditions(21), on improving intestinal health and SMW outcomes in our model of PDAC.

## Methods and materials

### Mouse model of PDAC-related skeletal muscle wasting

All experiments were approved by the University Committee on Animal Resources and were performed in compliance with the National Institutes of Health (NIH)-approved and University of Rochester-approved guidelines for the care and use of animals. Mice were maintained in a pathogen-free facility under an Institutional Animal Care and Use Committee’s (IACUC) approved protocol (protocol number: 2018-007). All mice were maintained in standard isolation cages with a 12:12h light-dark cycle with ad libitum access to water and standard chow. With no previously defined sexual dimorphism in this model, and on observation that male mice often fight and reinjure surgical wounds leading to complications, only female C57BL/6J mice were used (RRID:IMSR_JAX:000664).

Orthotopic injections were performed using non-metastatic KCKO cells (derived from KC mice: Ptf1a^tm1-cre/+^;Kras^tm4Tyj^) as previously described(19, 20, 22) to study PDAC-induced SMW. PDAC animals were monitored until “failure to thrive” endpoints were met and were euthanized via carbon dioxide overdose or cardiac puncture and secondary cervical dislocation. The criteria for which was approved by the University veterinarian and IACUC according to the Guide for the Care and Use of Laboratory Animals (8^th^ edition)(23). Additionally, although rare, KCKO tumor cells may escape the pancreas after injection. This will lead to ectopic growth and in some cases spread towards the thoracic cavity leading to impaired respiration. In these rare events when a mouse experienced atypical tumor growth and hampered breathing it was humanely euthanized as mentioned without meeting additional criteria. It is acknowledged that tumors at end of life may exceed 2 grams. As this is a “failure to thrive” model, animals are retained until meeting required endpoints as described before(19, 20, 24). As a tumor of this size can induce mechanical blockage in the intestines, animals with clear disruptions were excluded from this study.

For treatment experiments, NAC (Sigma #A7250) was dissolved in drinking water to a final concentration of 30 mM and corrected to a pH of 7.5. NAC water was changed weekly. Animals were allowed to freely drink NAC water.

### Dual energy X-ray absorptiometry (DEXA)

Lean mass was longitudinally assessed and quantified in all mice using an iNSiGHT VET DXA scanner as previously described(19, 24). Briefly, mice were placed in the prone position on the scanner bed with the limbs stretched away from the body. Using a free hand ROI tool, the lower limbs from the distal end of the femur to the ankle were highlighted and a semi-automated ROI feature reproducibly outlined the gastrocnemius and lower limbs. The average lean mass for the right and left limb was reported for each animal. Prior to the start of each experiment, mice received a baseline DEXA scan and were randomized into experimental groups based on DEXA and body weight. After tumor inoculation, mice were scanned weekly and received a final scan at euthanasia.

### Tissue collection and histology

At euthanasia the intestines were removed and processed for transcriptomics or histology. Briefly, the large intestine was cut at the cecum and rectum and measured from end to end as a measure of colon length (cm). Additionally, the small intestines were cut from the stomach and cecum and cut into three equal sections (as described in Figure 1). Intestines were flash frozen in liquid nitrogen and stored at -80°C for transcriptomics and GSH analysis or prepared for histology as previously described(25). Intestine Swiss-rolls were paraffin embedded and sectioned to 4 microns for hematoxylin and eosin (H&E) staining. H&E-stained sections were scanned using an Olympus VS120 slide scanner. Moreover, to quantify percent change in fecal moisture, the fecal contents were removed from the colon and weighed at the time of dissection, and 24 hours after drying.

**Figure 1.**
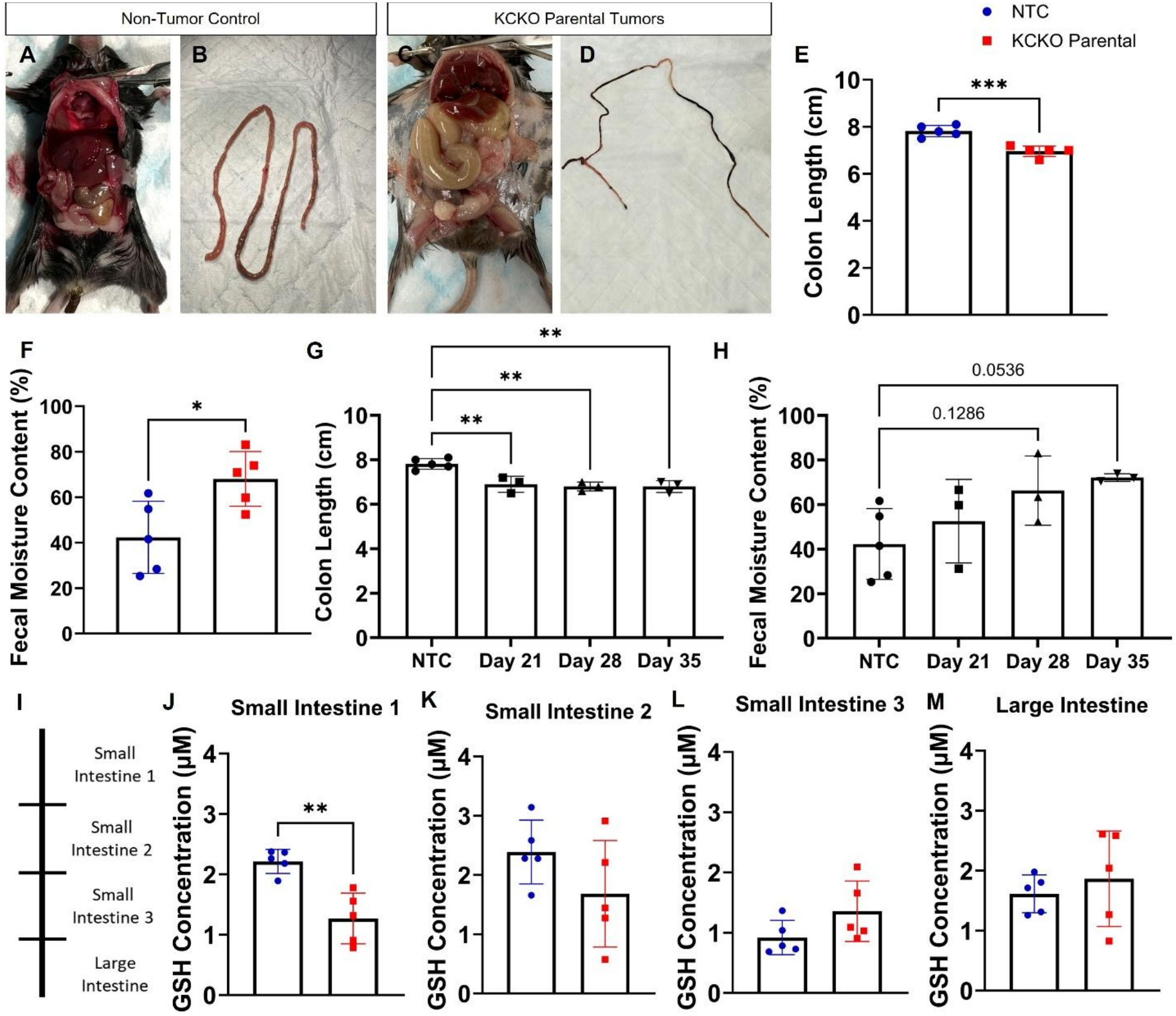
Tumor-bearing animals display poor intestinal health that correlates with reductions in intestinal glutathione. (**A-D**) Representative images of (**A-B**) an NTC animal with healthy intestines and (**C-D**) two independent tumor bearing animals that experience non-mechanically induced intestinal swelling (**C**), and apparent intestine tissue death(**D**). (**E-F**) Quantification of end-to-end colon length (cm) after separation from the cecum and rectum and fecal moisture content measured as a percent change in mass from dissection to 24 hours post dissection for NTC and PDAC bearing animals (n=5 per group). (**G-H**) Quantification of colon length and changes in fecal moisture measured at 3, 4, 5 weeks post tumor inoculation (n=3 mice per timepoint). (**I**) Depiction of how intestinal tissue was collected and segmented for measuring glutathione (GSH) levels. (**J-M**) Quantification of GSH levels (µM) in each intestinal segment measured by a commercially available GSH-Glo assay (n=5). Data presented as mean +/- std where \**P*<0.05, \*\**P*<0.01, \*\*\**P*<0.001 as assessed by an One-way ANOVA followed by a Dunnett’s multiple comparison test comparing each timepoint to NTC controls or unpaired Student’s t test.

### Glutathione assay

Intestinal GSH levels were measured using the GSH-Glo kit from Promega (V6911) according to manufacturer’s protocol. Briefly, frozen intestinal tissue was crushed on dry ice and 10 mg from each sample were homogenized in a phosphate-buffered saline (PBS) solution containing 2 mM EDTA using 2.8 mm ceramic bead tubes (VWR #19-628-3) and bead mill. After centrifugation, 50 µL of solution was added to a 96 well plate in triplicates. 50 µL of GSH-Glo reagent was added to each well and incubated for 30 minutes at room temperature. 100 µL of luciferin detection solution was added for 15 minutes and luminescence was recorded on a Biotek SynergyMx plate reader with an integration time of one second. GSH levels are calculated using the standard solution provided in the kit.

### RNA isolation and transcriptomics

Intestinal tissue was homogenized in TRIzol (Thermo #15596018) and β-mercaptoethanol with 2.8 mm ceramic bead tubes (VWR #19-628-3) and bead mill. RNA was isolated using a Zymo Quick-RNA Miniprep kit (Zymo #R1054) following manufacturers protocol. The Illumina Stranded mRNA Sample Preparation Kit (Illumina, San Diego, CA) was used for next generation sequencing library construction per manufacturer’s protocols. Briefly, mRNA was purified from **100ng** total RNA with oligo-dT magnetic beads and fragmented. First-strand cDNA synthesis was performed with random hexamer priming followed by second-strand cDNA synthesis using dUTP incorporation for strand marking. End repair and 3′ adenylation was then performed on the double stranded cDNA. Illumina adaptors were ligated to both ends of the cDNA and amplified with PCR primers specific to the adaptor sequences to generate cDNA amplicons of approximately 200-500bp in size. The amplified libraries were sequenced using the NovaSeqX Plus sequencer (Illumina, San Diego, CA) and paired-end reads of 150nt were generated for each sample.

### ELISA

Prior to ELISA analysis, serum protein content was quantified using a Bicinchoninic Acid assay protein assay kit (Thermo #23225) and manufacturer protocols. Protein samples were diluted 1,000,000-fold and analyzed for Albumin concentration via manufacturer protocol (RayBiotech #ELM-Albumin).

### Statistical analysis

Kaplan-Meier estimator of survival was used to quantify differences in animal survival between groups. An unpaired Student’s t test was used to compare two groups and a One-way ANOVA followed by a Tukey’s multiple comparison test was used to compare three or more groups when appropriate. For time course measures of colon length and fecal moisture content, a One-way ANOVA was performed followed by a Dunnett’s multiple comparison test comparing each timepoint to NTC controls. Analyses were performed using GraphPad Prism software (GraphPad Prism, RRID:SCR_002798) version 10.4.1. *P*<0.05 was considered significant (\**P*<0.05, \*\**P*<0.01, \*\*\**P*<0.001, \*\*\*\**P*<0.0001).

## Results

### PDAC promotes intestinal dysfunction and loss of glutathione

Using our well characterized model of PDAC-associated SMW(20, 26), we observed that PDAC bearing mice experienced significant gross morphological changes in their intestines compared to healthy NTC animals (Fig. 1A-D). Two independent examples depict intestinal swelling independent of mechanical tumor obstructions (Fig. 1C), and reductions in intestinal diameter and necrosis (Fig. 1D). Moreover, at end of life, PDAC animals displayed significantly reduced colon length (Fig. 1E) indicative of inflammation and significantly increased fecal moisture content (Fig. 1F) suggestive of reduced colonic function. To identify the time dependent onset of intestinal dysfunction, animals were sacrificed weekly starting at day 21 post tumor inoculation until the onset of wasting at day 35. While colon length was significantly reduced at all time points (Fig. 1G), fecal moisture content displayed an increasing trend through day 35 (Fig. 1H). Lastly, the intestines were harvested and segmented (Fig. 1I) and GSH levels were measured(25). Interestingly, the proximal region of the small intestine (SI1) displayed a significant reduction in GSH levels. No differences in GSH levels were observed in other portions of the intestinal tract (Fig. 1J-M). Together, these data suggest that intestinal dysfunction during PDAC develops prior to the onset of SMW and is accompanied by decreases in GSH levels.

### PDAC induces transcriptional changes in the small intestine in genes encoding enzymes that support GSH synthesis

Bulk RNA sequencing was performed on proximal small intestines described in Figure 1. Principal component analysis identified distinct transcriptional profiles for NTC and PDAC bearing animals (Fig. 2A). Enrichr analysis highlighted significant downregulations in genes related to GSH biosynthesis and metabolism in PDAC bearing animals (Fig. 2B). Additionally, in PDAC animals, sequencing data demonstrated significant decreases in *Gclm* and *Gss* transcripts, genes encoding key enzymes in GSH production (Fig. 2C-E). These data demonstrate that intestinal tissue from PDAC-bearing animals is transcriptionally distinct, with lower expression of genes encoding GSH-synthesizing enzymes.

**Figure 2.**
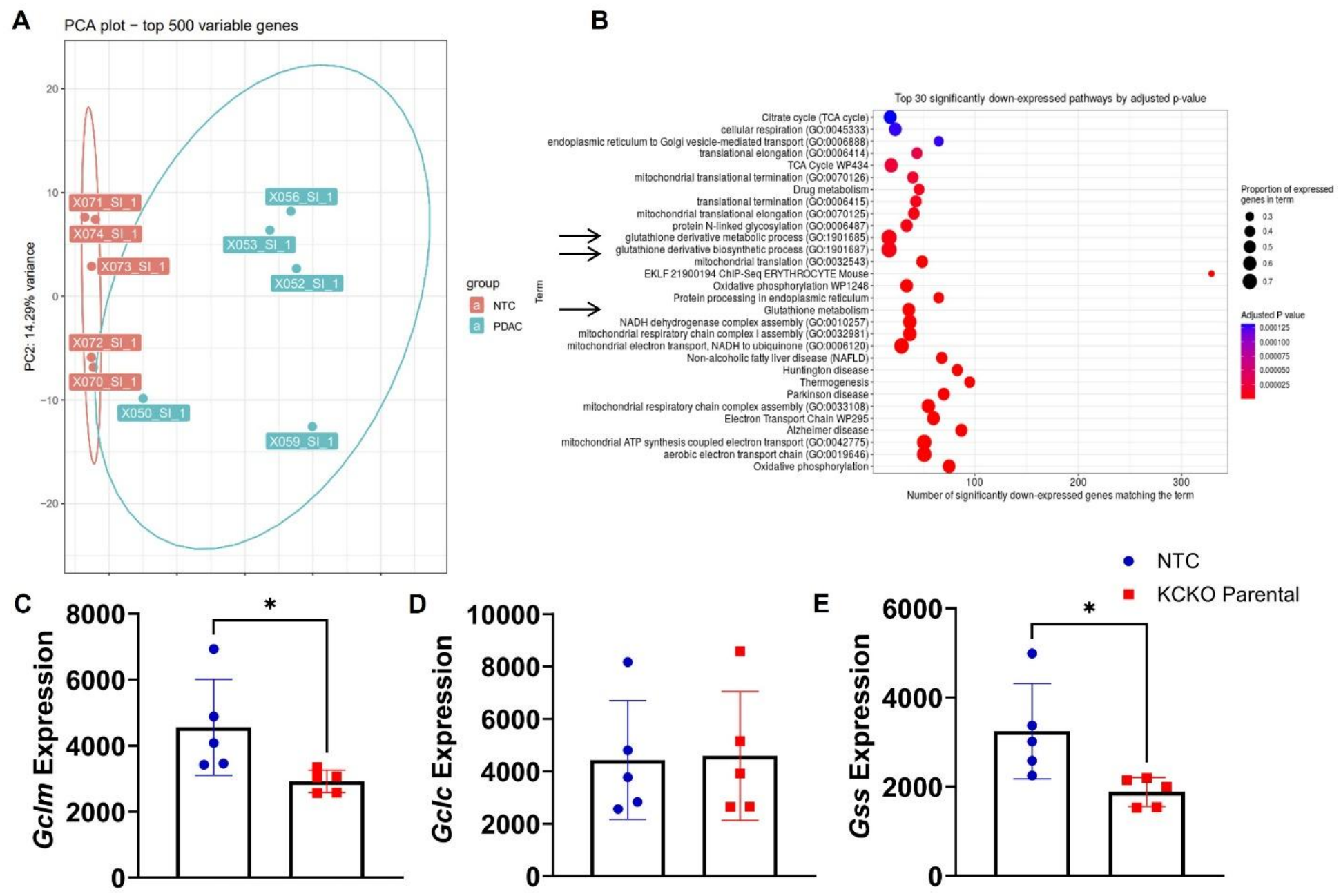
Transcriptomics supports reduced glutathione production in the small intestines of tumor bearing animals. (**A**) PCA blot identifying distinct transcriptomic profiles for small intestines of NTC and KCKO parental animals. (**B**) Enrichr analysis on small intestine tissue highlighting the top 30 significantly down regulated pathways in PDAC mice compared to NTC animals with pathways related to glutathione production indicated by arrows (“glutathione derivative metabolic pathways” (GO: 1901685), “glutathione derivative biosynthetic pathways” (GO: 1901687), “glutathione metabolism”). Note: animal numbers 070-074 represent NTC tissue and animal numbers 050-059 represent tumor bearing animals. (**C-D**) Quantification of gene count from bulk transcriptomic data for genes related to glutathione production (**C**) *Gclm*, (**D**) *Gclc*, and (**E**) *Gss*. n=5 mice per group. Data presented as mean +/- std where \**P*<0.05 as assessed by an unpaired Student’s t test.

### N-Acetyl Cysteine supplementation attenuates intestinal dysfunction in PDAC-bearing animals

Administration of oral NAC has been shown previously to restore GSH levels in mice and humans(21, 27). Based on our observation that the intestinal tract in PDAC mice experienced morphological changes and decreased GSH levels, we tested the effect of NAC in attenuating intestinal dysfunction in PDAC-bearing animals. Animals received NAC prior to tumor inoculation (-3 days; “early”) or at day 28 post tumor inoculation (+28 days; “late”) based on the time dependent onset of intestinal abnormalities and wasting at day 38. Histopathology of the proximal end of the small intestine (SI1) showed significant loss of villi structure that mimics necrotizing enterocolitis(28) in the PDAC bearing animals compared to NTC animals (Fig. 3A-B). NAC treatment completely ameliorated intestinal health in the “early” cohort, while the “late” cohort showed only partial improvements (Fig. 3C-D). In line with these phenotypes, the “early” cohort showed improved colon length and fecal moisture, whereas this was less pronounced in the “late” cohort (Fig. 3E-F). Overall, these data suggest that NAC treatment can attenuate the decline in intestinal health during PDAC, and early treatment may be most beneficial.

**Figure 3.**
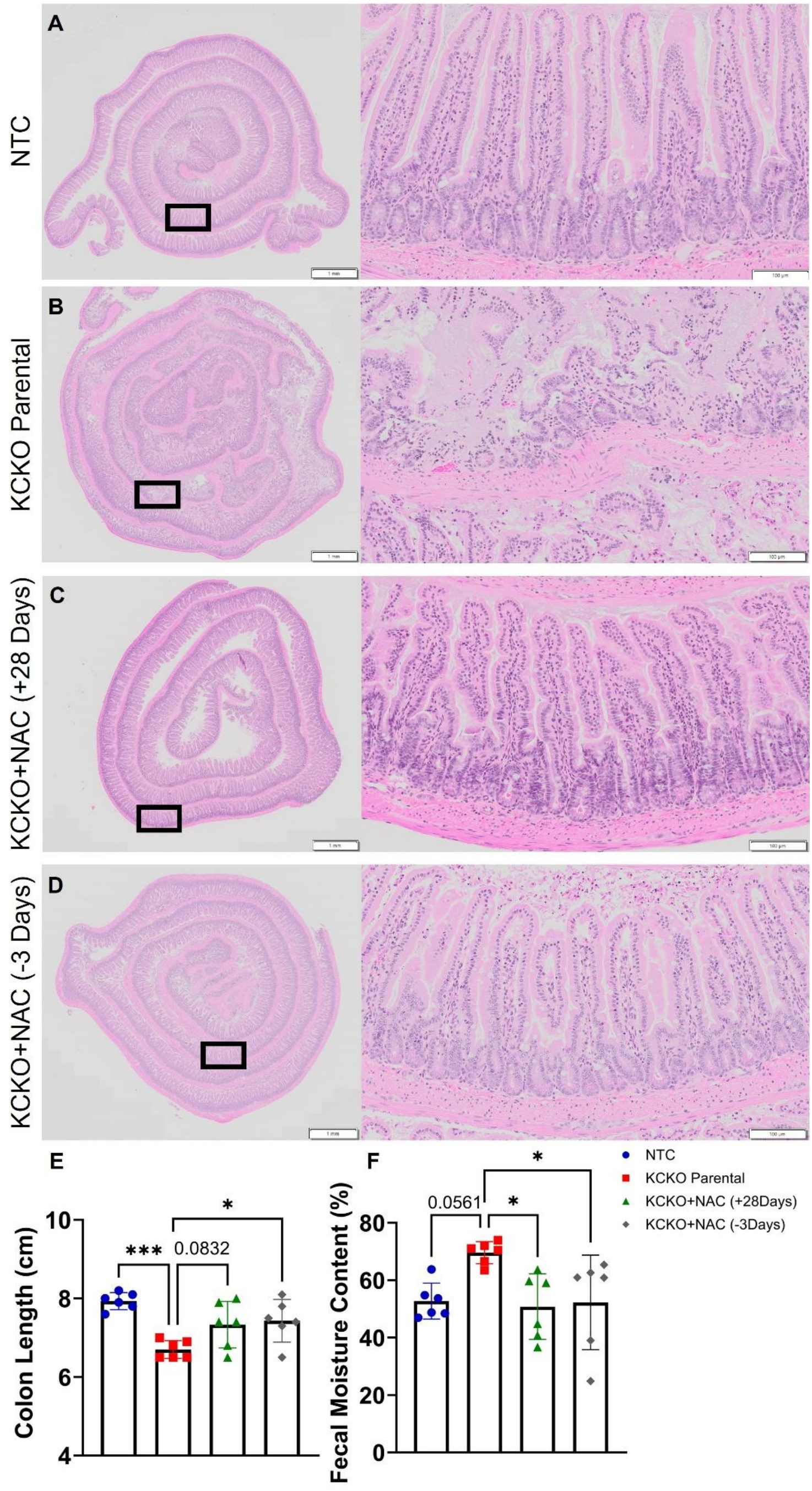
NAC treatment preserves changes in intestinal morphology in mice with PDAC. (**A-D**) Representative 1 (scale bar: 1 mm) and 10X (scale bar: 100 µm) H&E-stained intestine sections from (**A**) NTC, (**B**) untreated KCKO parental, (**C**) NAC treated animals starting +28days tumor inoculation, and (**D**) NAC treated animals starting -3days prior to tumor inoculation. Note: The black box indicates the region displayed in the 10X image. (**E-F**) Quantification of colon length (cm) (**E**) and percent change in fecal moisture (**F**) at end of life for each group (n=6). Data presented as mean +/- std where *P*<0.01 is trending, \**P*<0.05, \*\*\**P*<0.001 as assessed by One-way ANOVA followed by Tukey’s multiple comparison test.

### NAC treatment alone fails to attenuate PDAC-associated SMW

Surprisingly, while NAC treatment significantly improved intestinal outcomes, there was no significant increase in overall survival (PDAC: T_1/2_=52.5 days, +28days: T_1/2_=52 days, -3days: T_1/2_=54 days) (Fig. 4A). Additionally, each tumor bearing group lost significant lean mass compared to NTC animals at median survival (Fig. 4B) as measured via DEXA and exhibited significantly lower tumor-free body weight at sacrifice (Fig. 4C). Furthermore, there was no difference in excised tumor weight at sacrifice between tumor bearing groups (Fig. 4D). Importantly, there were no significant differences in serum albumin levels at end of life in any group (Fig. 4E) indicating that onset of SMW and intestinal distress may not be a result of malabsorption or malnutrition.

**Figure 4.**
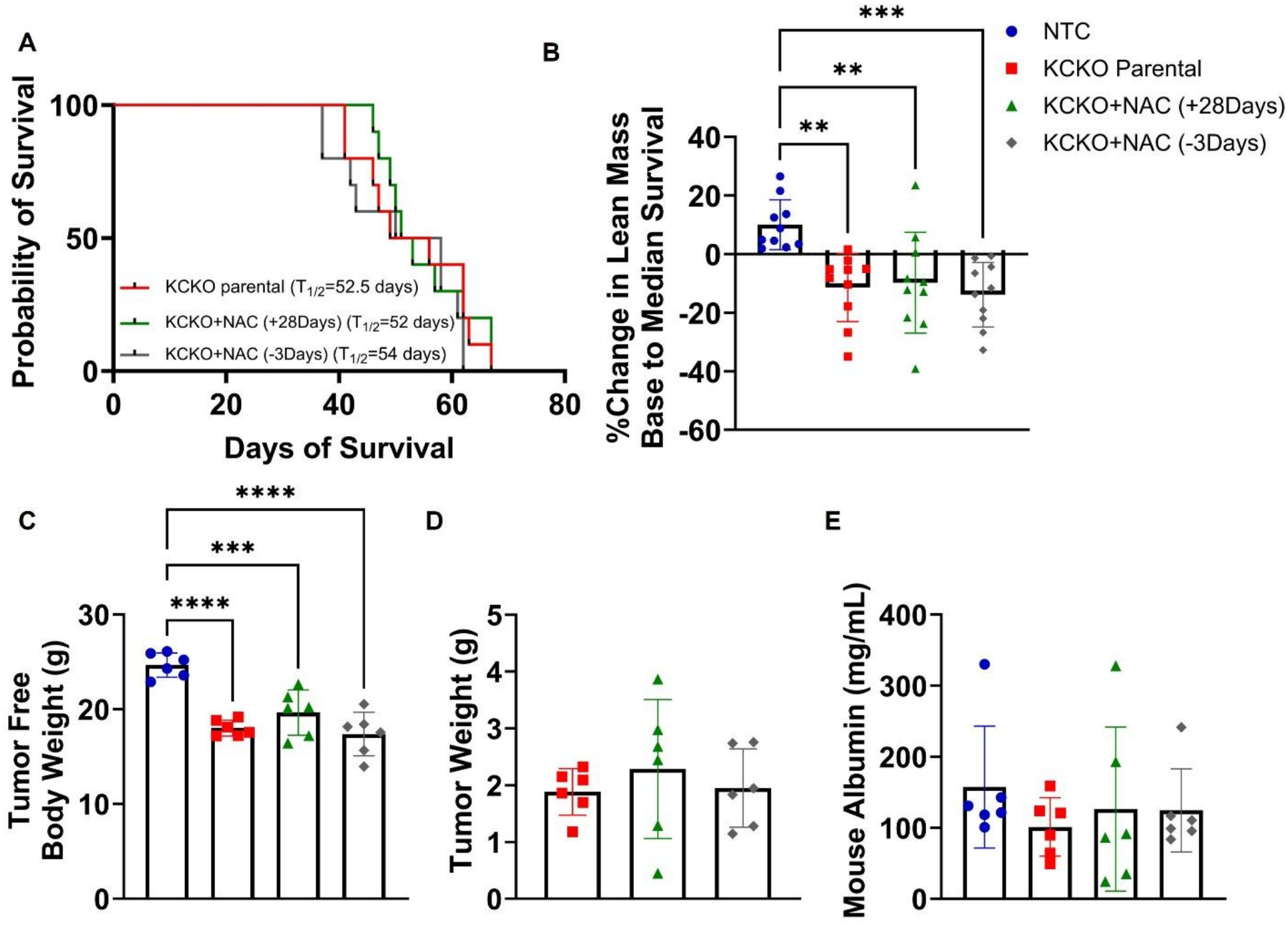
NAC administration has no beneficial impact on overall survival and PDAC-associated SMW. (**A**) Kaplan-Meier analysis of PDAC mice that received no treatment (T_1/2_=52.5 days), NAC +28days (T_1/2_=52 days), and NAC -3days (T_1/2_=54 days). (**B**) The percent change in DEXA measured lower limb lean mass from baseline to median survival timepoint highlighting a loss of lean mass in all PDAC groups compared to NTC animals. (**C**) Tumor-free body weights at sacrifice. (**D**) Quantification of excised tumor mass (g) at end of life. (**E**) ELISA quantified serum albumin levels as a biomarker of malnutrition. n=10 mice per group total. n=6 per group for C-D) based on the lowest common denominator of animals not lost to attrition. \*\**P*<0.01, \*\*\**P*<0.001 as assessed by One-way ANOVA followed by Tukey’s multiple comparison test.

## Discussion

PDAC is a devastating disease characterized by a low survival rate, poor quality of life, and high rates of SMW(4, 5). Cancer-associated SMW is a complex, multifactorial syndrome accompanied by disruptions to skeletal muscle homeostasis, inflammatory responses and systemic metabolism(29). Despite significant advances in understanding the progression of SMW in various cancer diagnoses, there are still no FDA approved medications to treat SMW and more work must be done to investigate underlying mechanisms that lead to targeted therapeutics(7).

Importantly, it is known that cancer leads to a disruption in gut barrier function and morphology in conjunction with progressive SMW(30). However, to our knowledge this has only been shown in breast(17) and colon cancer-associated SMW(16, 31), and has not yet been shown in PDAC-associated SMW. As such, we demonstrate that a non-metastatic preclinical KCKO model of PDAC-associated SMW experiences significant changes in large intestine length and absorptive potential, indicative of severe gut dysfunction and inflammation(32–35). We further demonstrate that altered intestinal health is concurrent with reductions in intestinal GSH and significant transcriptional reductions in pathways related to GSH synthesis. It has long been understood that GSH is necessary for maintaining intestinal function(36, 37) and that endogenous GSH administration can restore morphology(21), even in colon cancer induced SMW(17). However, the mechanism in which cancer leads to dysregulated intestinal GSH synthesis is not well understood and we find that our previously established model of PDAC can be used to interrogate such mechanisms moving forward. Notably, there are links between PDAC progression and disrupted gut microbiota(38), gut dysbiosis and SMW(39), and microbiota and intestinal GSH production(40) that should be further explored in combination. Future studies using our model of PDAC-associated SMW should work to identify the mechanism in which PDAC progression leads to dysregulated GSH production in the intestine and understand the clinical relevance in patients.

Based on our observation that PDAC promotes loss of intestinal GSH and changes in intestinal morphology along with previous work from our lab demonstrating sufficiency in loss of intestine GSH to promote SMW(18), we tested the efficacy of administering GSH precursor, NAC, in attenuating PDAC-associated SMW. Excitingly, we observed significant improvements in intestinal morphology when mice received NAC dissolved in drinking water prior to tumor inoculation (-3days; “early”) and prior to the onset of SMW (+28days; “late”). This suggests that elevating antioxidant levels can help delay the onset of and reverse dysfunction as shortening of colon length occurred as early as 21 days post inoculation in our model. However, despite ameliorating intestinal dysfunction with NAC treatment, it was not successful in attenuating the loss of lean mass or improving survival. We also show that albumin levels are non-significantly different between all cohorts which supports evidence that SMW is a distinct metabolic syndrome(41) and not the result of malnutrition or malabsorption(42). Additionally, despite a complex relationship between cancer and antioxidant levels(43) NAC did not have an effect on tumor size at end of life. Taken together, our group has shown that GSH deficiency may be sufficient to promote a SMW phenotype but is not necessary in the context of PDAC-associated SMW, suggesting that there are other predominate underlying mechanisms. While disruptions in gut health has been identified as a contributing factor in cancer-associated SMW, PDAC tumors have been shown to disrupt hepatic function, mental function, and adipose tissue leading to SMW(5). Moreover, the tumor is known to secrete inflammatory and pro-catabolic factors that directly induce SMW(44). While these mechanisms are not fully understood, the model used in this study allows for the investigation of how tumor-secreted factors interact with gut health and potentiate cancer-associated SMW. In the least, we identify a role for antioxidant supplementation in improving intestinal health during PDAC that when combined with targeted therapeutics may improve patient outcomes and quality of life which must be further explored.

There are several limitations for this study. First, this study was intended as an exploratory investigation into the relationship between intestinal GSH availability, intestinal dysfunction, and PDAC-associated SMW rather than a comprehensive mechanistic analysis. Consequently, the molecular mechanisms underlying intestinal GSH depletion and the beneficial effects of NAC supplementation remain unclear. However, these preliminary findings provide a foundation for future studies aimed at identifying the pathways responsible for intestinal GSH dysregulation and its contribution to intestinal health during PDAC progression. Future studies will begin by assessing changes in the systemic metabolic signature following NAC supplementation. Second, food intake was not tracked for this study, which would be important to understand if changes in intestinal structure impact willingness to eat in our model. Future work should utilize metabolic cages to track food intake and energy expenditure in PDAC animals with and without NAC supplementation. Lastly, this study is performed exclusively in females and should be repeated in males to assess potential dimorphism.

## List of abbreviations

DEXA: Dual energy x-ray absorptiometry
GCLC: Glutamate-cysteine ligase catalytic subunit
GSH: Glutathione
NAC: N-Acetyl-Cysteine
NTC: Non-tumor control
PDAC: Pancreatic ductal adenocarcinoma
ROS: Reactive oxygen species
SMW: Skeletal muscle wasting

## Declarations

### Ethics approval and consent to participate

All studies involving mice were reviewed and approved by the University of Rochester Institutional Animal Care and Use Committee (IACUC) under protocol number 2018-007. The procedures were conducted in accordance with the guidelines of the IACUC.

### Consent for publication

All parties have consented to be part of this publication.

### Availability of data and materials

The data discussed in this publication have been deposited in NCBI’s Gene Expression Omnibus(45) and are accessible through GEO Series accession number GSE324473 (https://www.ncbi.nlm.nih.gov/geo/query/acc.cgi?acc=GSE324473).

### Authors’ contributions

Z.S., E.T., G.A., I.H., and C.C. conceived and designed research; Z.S. performed experiments; Z.S. analyzed data; Z.S., E.T., G.A., I.H., and C.C. interpreted results of experiments; Z.S. prepared figures; Z.S. drafted manuscript; Z.S., E.T., G.A., I.H., and C.C. edited and revised manuscript; Z.S., E.T., G.A., I.H., and C.C. approved final version of manuscript.

## Acknowledgements

We thank the members of the Histology, Biochemistry & Molecular Imaging Core in the Center for Musculoskeletal Research and the Genomics Research Core in the Wilmot Cancer Institute.

## References

1. Mariean CR, Tiucă OM, Mariean A, Cotoi OS. Cancer Cachexia: New Insights and Future Directions. Cancers (Basel). 2023;15(23).

2. Ni J, Zhang L. Cancer Cachexia: Definition, Staging, and Emerging Treatments. Cancer Manag Res. 2020;12:5597–605.

3. Fearon KC, Voss AC, Hustead DS. Definition of cancer cachexia: effect of weight loss, reduced food intake, and systemic inflammation on functional status and prognosis2. The American Journal of Clinical Nutrition. 2006;83(6):1345–50.

4. Hou YC, Chen CY, Huang CJ, Wang CJ, Chao YJ, Chiang NJ, et al. The Differential Clinical Impacts of Cachexia and Sarcopenia on the Prognosis of Advanced Pancreatic Cancer. Cancers (Basel). 2022;14(13).

5. Poulia KA, Sarantis P, Antoniadou D, Koustas E, Papadimitropoulou A, Papavassiliou AG, et al. Pancreatic Cancer and Cachexia-Metabolic Mechanisms and Novel Insights. Nutrients. 2020;12(6).

6. Permuth JB, Park MA, Chen DT, Basinski T, Powers BD, Gwede CK, et al. Leveraging real-world data to predict cancer cachexia stage, quality of life, and survival in a racially and ethnically diverse multi-institutional cohort of treatment-naïve patients with pancreatic ductal adenocarcinoma. Front Oncol. 2024;14:1362244.

7. Yoon SL, Grundmann O, Rogers S, Schlaeger JM, Han B, Agyare E, et al. Cachexia in Pancreatic Cancer: New Insights to Impact Quality of Life and Survival. Nutrients. 2025;17(19).

8. Hanahan D. Hallmarks of Cancer: New Dimensions. Cancer Discovery. 2022;12(1):31–46.

9. Perillo B, Di Donato M, Pezone A, Di Zazzo E, Giovannelli P, Galasso G, et al. ROS in cancer therapy: the bright side of the moon. Experimental & Molecular Medicine. 2020;52(2):192–203.

10. Harris Isaac S, Treloar Aislinn E, Inoue S, Sasaki M, Gorrini C, Lee Kim C, et al. Glutathione and Thioredoxin Antioxidant Pathways Synergize to Drive Cancer Initiation and Progression. Cancer Cell. 2015;27(2):211–22.

11. Schumacker Paul T. Reactive Oxygen Species in Cancer: A Dance with the Devil. Cancer Cell. 2015;27(2):156–7.

12. Bansal A, Simon MC. Glutathione metabolism in cancer progression and treatment resistance. Journal of Cell Biology. 2018;217(7):2291–8.

13. Mailloux RJ, McBride SL, Harper M-E. Unearthing the secrets of mitochondrial ROS and glutathione in bioenergetics. Trends in Biochemical Sciences. 2013;38(12):592–602.

14. Alves C, Goodyear L, Brum P. Muscle metabolic stress determines cancer cachexia severity in mice. Frontiers in Physiology. 2022;Volume 13 - 2022.

15. Barreiro E, de la Puente B, Busquets S, López-Soriano FJ, Gea J, Argilés JM. Both oxidative and nitrosative stress are associated with muscle wasting in tumour-bearing rats. FEBS Letters. 2005;579(7):1646–52.

16. Costa RGF, Caro PL, de Matos-Neto EM, Lima J, Radloff K, Alves MJ, et al. Cancer cachexia induces morphological and inflammatory changes in the intestinal mucosa. J Cachexia Sarcopenia Muscle. 2019;10(5):1116–27.

17. Sestak SS, da Motta Lima FG, de Oliveira AP, Barateiro L, Vieira-Frez FC, de Souza SRG, et al. Effects of cancer-induced cachexia and administration of L-glutathione on the intestinal mucosa in rat. Amino Acids. 2024;56(1):30.

18. Asantewaa G, Tuttle ET, Ward NP, Kang YP, Kim Y, Kavanagh ME, et al. Glutathione synthesis in the mouse liver supports lipid abundance through NRF2 repression. Nature Communications. 2024;15(1):6152.

19. Sechrist ZR, Belcher DJ, Patel NR, Pittman ZJ, Schwarz EM, Cole CL. Ablation of Tumor-Derived IGFBP-3 Attenuates Cancer-Associated Skeletal Muscle Wasting in Murine Pancreatic Cancer. Am J Physiol Cell Physiol. 2026.

20. Cole CL, Bachman JF, Ye J, Murphy J, Gerber SA, Beck CA, et al. Increased myocellular lipid and IGFBP-3 expression in a pre-clinical model of pancreatic cancer-related skeletal muscle wasting. J Cachexia Sarcopenia Muscle. 2021;12(3):731–45.

21. Atkuri KR, Mantovani JJ, Herzenberg LA, Herzenberg LA. N-Acetylcysteine--a safe antidote for cysteine/glutathione deficiency. Curr Opin Pharmacol. 2007;7(4):355–9.

22. Besmer DM, Curry JM, Roy LD, Tinder TL, Sahraei M, Schettini J, et al. Pancreatic ductal adenocarcinoma mice lacking mucin 1 have a profound defect in tumor growth and metastasis. Cancer Res. 2011;71(13):4432–42.

23. Guide for the Care and Use of Laboratory Animals. The National Academies Collection: Reports funded by National Institutes of Health. 8th ed. Washington (DC)2011.

24. Sechrist ZR, Lee G, Schwarz EM, Cole CL. Validation of dual energy X-ray absorptiometry for longitudinal quantification of tumor burden in a murine model of pancreatic ductal adenocarcinoma. PLOS ONE. 2024;19(1):e0292196.

25. Bialkowska AB, Ghaleb AM, Nandan MO, Yang VW. Improved Swiss-rolling Technique for Intestinal Tissue Preparation for Immunohistochemical and Immunofluorescent Analyses. J Vis Exp. 2016(113).

26. Cole CL, Beck CA, Robinson D, Ye J, Mills B, Gerber SA, et al. Dual Energy X-ray Absorptiometry (DEXA) as a longitudinal outcome measure of cancer-related muscle wasting in mice. PLoS One. 2020;15(6):e0230695.

27. Schmitt B, Vicenzi M, Garrel C, Denis FM. Effects of N-acetylcysteine, oral glutathione (GSH) and a novel sublingual form of GSH on oxidative stress markers: A comparative crossover study. Redox Biol. 2015;6:198–205.

28. Tanner SM, Berryhill TF, Ellenburg JL, Jilling T, Cleveland DS, Lorenz RG, et al. Pathogenesis of necrotizing enterocolitis: modeling the innate immune response. Am J Pathol. 2015;185(1):4–16.

29. Xiao A, Feng Y, Yin B, Zhang J, Cao Z, Liu X, et al. Pancreatic cancer cachexia: A systemic consequence of multi-organ interactions. hLife. 2025;3(12):576–614.

30. Klein GL, Petschow BW, Shaw AL, Weaver E. Gut barrier dysfunction and microbial translocation in cancer cachexia: a new therapeutic target. Curr Opin Support Palliat Care. 2013;7(4):361–7.

31. Bindels LB, Neyrinck AM, Loumaye A, Catry E, Walgrave H, Cherbuy C, et al. Increased gut permeability in cancer cachexia: mechanisms and clinical relevance. Oncotarget. 2018;9(26):18224–38.

32. Wen XD, Wang CZ, Yu C, Zhao L, Zhang Z, Matin A, et al. Panax notoginseng attenuates experimental colitis in the azoxymethane/dextran sulfate sodium mouse model. Phytother Res. 2014;28(6):892–8.

33. Zhou Y, Ji G, Yang X, Chen Z, Zhou L. Behavioral abnormalities in C57BL/6 mice with chronic ulcerative colitis induced by DSS. BMC Gastroenterol. 2023;23(1):84.

34. Nakanishi T, Drueke TB, Kuragano T. Mechanism of reduced intestinal phosphate absorption by tenapanor: a hypothesis. Clinical Kidney Journal. 2025;19(1).

35. Sang X, Wang Q, Ning Y, Wang H, Zhang R, Li Y, et al. Age-Related Mucus Barrier Dysfunction in Mice Is Related to the Changes in Muc2 Mucin in the Colon. Nutrients. 2023;15(8):1830.

36. Sido B, Hack V, Hochlehnert A, Lipps H, Herfarth C, Dröge W. Impairment of intestinal glutathione synthesis in patients with inflammatory bowel disease. Gut. 1998;42(4):485–92.

37. Mårtensson J, Jain A, Meister A. Glutathione is required for intestinal function. Proc Natl Acad Sci U S A. 1990;87(5):1715–9.

38. Hong J, Fu Y, Chen X, Zhang Y, Li X, Li T, et al. Gut microbiome changes associated with chronic pancreatitis and pancreatic cancer: a systematic review and meta-analysis. Int J Surg. 2024;110(9):5781–94.

39. VanderVeen BN, Cardaci TD, Bullard BM, Madden M, Li J, Velazquez KT, et al. Involvement of the gut microbiota in cancer cachexia. Am J Physiol Cell Physiol. 2024;327(3):C661–c70.

40. Mardinoglu A, Shoaie S, Bergentall M, Ghaffari P, Zhang C, Larsson E, et al. The gut microbiota modulates host amino acid and glutathione metabolism in mice. Molecular Systems Biology. 2015;11(10):MSB156487.

41. Gaafer OU, Zimmers TA. Nutrition challenges of cancer cachexia. Journal of Parenteral and Enteral Nutrition. 2021;45(S2):S16–S25.

42. Gaafer OU, Zimmers TA. Nutrition challenges of cancer cachexia. JPEN J Parenter Enteral Nutr. 2021;45(S2):16–25.

43. Schmidt S, Qiao X, Bergö MO. Effects of antioxidants on cancer progression. EMBO Mol Med. 2025;17(8):1896–901.

44. Cole CL, Kleckner IR, Jatoi A, Schwarz EM, Dunne RF. The Role of Systemic Inflammation in Cancer-Associated Muscle Wasting and Rationale for Exercise as a Therapeutic Intervention. JCSM Clin Rep. 2018;3(2).

45. Edgar R, Domrachev M, Lash AE. Gene Expression Omnibus: NCBI gene expression and hybridization array data repository. Nucleic Acids Res. 2002;30(1):207–10.

